# Engineering host-directed immunostimulatory nanoparticles for protection against influenza A infection

**DOI:** 10.64898/2026.12.18.775282

**Authors:** Shadin Doski, Alexa Stern, Taj Yeruva, Gregg A. Duncan

## Abstract

Host-directed, interferon (IFN)-mediated antiviral therapies are a promising strategy to stop the spread of respiratory viruses such as influenza A virus (IAV) and have a lower risk of antiviral resistance compared to other treatments. Poly inosinic poly cytidylic acid (poly(IC)) is a double stranded RNA that acts as a viral mimetic and is a highly potent IFN stimulating agent that has been shown *in vitro* to protect against an array of viruses. However, this has yet to translate into clinical success, potentially due to its instability and other physiological barriers to delivery. To address these limitations, we sought to package poly(IC) into polymeric nanoparticles (NPs) consisting of cationic polyethylene imine (PEI) conjugated to polyethylene glycol (PEG) as a promising new formulation that can safely and successfully protect against influenza (IAV) infection. Using this formulation approach, we generated polyIC-containing polyplexes with sizes on the order of 100 nm in diameter appropriate for mucosal delivery via the intranasal route. PEI-polyIC NPs were able to induce type 1 IFN in A549 grown in 2D and type 3 IFN, IFN-λ, in A549 human lung epithelial model established at air-liquid interface. Pre-treatment of these cellular models with PEI-polyIC NPs 24 hours before challenge with IAV led to significant (∼50% or greater) decreases in viral load. In addition, we found our NP formulation reduces IAV infection by ∼72% in a fully differentiated primary normal human airway cultures. We also found our formulation was well tolerated *in vivo* following intranasal delivery to mice and elicited greater antiviral IFN responses locally in the nasal tract as compared to free poly(IC). Taken together, our findings demonstrate a new NP-based approach to deliver poly(IC) to the airways, providing a promising strategy to stimulate local antiviral immunity and host-mediated protection from IAV infection as well as potentially other respiratory viruses.

## Introduction

Influenza A virus (IAV) is a pathogen of global concern responsible for seasonal respiratory infections and four pandemics since the 20th century^1^. Between 1999-2015, influenza accounted for over 290,000 deaths globally^2^. IAV is an enveloped virus with a negative sense single stranded and segmented genome^3^. Antiviral therapies against IAV and other respiratory viruses remain an important modality to prevent viral spread and severe illness^4^. Traditionally, antivirals are developed to target key steps in the viral life cycle. However, resistant strains of IAV can emerge over time with these classes of drugs. The limitations of existing preventative strategies can be attributed, at least in part, to the high rate of antigenic drift of IAV where vaccination alone has proven insufficient to prevent infection. As such, layering of preventative measures against flu transmission can help to limit health impacts and motivates further development of pre- and post-exposure prophylactics to reduce IAV infections^5^.

A strategy explored as an antiviral treatment against IAV and other pathogens is to target the host’s innate immune response to viral infection through interferon (IFN) mediated signaling^6,7^. IFN is secreted extracellularly and acts in an autocrine and paracrine fashion to induce transcription of interferon stimulated genes (ISG)^8^. ISGs induce a wide breadth of effects to contain viral pathogens^7^. There are two main types of antiviral IFN, type 1 which includes IFN-α and IFN-β and type 3 which includes IFN-λ. While IFN subtypes share some overlapping functions, Type 1 IFNs (IFN-α, IFN-β) generally elicit a more potent and ubiquitous protective effect via antiviral responses mediated by a range of cell types. However, type 1 IFNs can have undesirable inflammatory effects and in contrast, Type 3 IFNs (IFN-λ) have been found to be more tolerable with their stimulatory functions largely restricted to epithelial cells. Considering this, delivery of recombinant IFN has been investigated as a biologic therapy in clinical trials across a number of respiratory infectious diseases^9–21^. For example, a prior clinical trial evaluated the effectiveness of a three-dose regimen of subcutaneous IFN-β to household members of SARS-COV-2 infected patients and saw a decrease in transmission when the viral load of the index case was high^20^. In a separate trial, a seven-dose regimen of intranasally delivered IFN-α observed a decrease in the incidence of rhinovirus and reduction in days of symptoms from breakthrough infections within household members^21^. Furthermore, a study delivering intranasal IFN-α daily to cancer patients also saw significant decrease in incidence of COVID-19^13^. This implies that route of delivery affects efficacy of the therapeutic where intranasal delivery favors robust stimulation of local mucosal immunity whereas subcutaneous delivery may favor systemic immunity^22,23^.

Polyinosinic polycytidylic acid (poly(IC)), a TLR3 agonist, is an immunostimulant that’s been shown to both reduce and protect against infections by IAV and several other viral pathogens such as hepatitis virus, SARS-COV, and rhinovirus through stimulation of IFN^24–27^. Importantly, poly(IC) can induce both type 1 and 3 IFN production to mimic the innate immune response to infection. However, past clinical studies of intranasal poly(IC) delivery to prevent infection by rhinovirus or influenza observed significant reduction in upper respiratory infection symptoms, but inconsistent effects on the extent of viral shedding^28^. It was also noted that minimal amounts of IFN were detected in nasal washings, suggesting poly(IC) may not have been able to reach the epithelium and stimulate a robust response. To improve intracellular delivery and protection within the airway epithelium, poly(IC) can also be encapsulated in a nanoparticle (NP) polyplex using cationic polymer and lipid-based biomaterials. For example, polyethyleneimine (PEI) is a cationic polymer able to package nucleic acids into NP via electrostatic interactions between net-positively charged PEI and net-negatively charged poly(IC). PEI has a demonstrated capacity to improve the bioavailability of nucleic acid cargo with high transfection efficiency and effective endosomal escape^29,30^. PEI has also been previously investigated as a mucosal adjuvant^31^, which may provide carrier-mediated activation of an antiviral response as well as act as an excipient to stabilize poly(IC). Incorporating copolymers of PEI with polyethylene glycol (PEG) into polyplex formulations has also been shown to improve their safety profile, *in vivo* stability, and penetration through mucus for inhaled gene delivery applications^32^.

The goal of this study was to develop a formulation strategy to safely and efficiently deliver poly(IC) to the airway epithelium, thereby stimulating protective IFN response against IAV infections. We formulated NPs using PEI and PEI-PEG that can condense and encapsulate the poly(IC), reducing the size and shielding the charge. Antiviral function of the formulations were tested using *in vitro* human airway epithelial models and *in vivo* mouse models to determine their potential utility as an intranasally administered prophylactic treatment. Our NPs, named Host Immunostimulatory Nanoparticles for Antiviral Responses (HINAR), were able to reduce influenza infection *in vitro* without cytological damage. They were also able to elicit IFN and type 1 inflammatory response in an *in vivo* mouse model without gross tissue damage. Together, these studies establish a new nanoparticle-based strategy for antiviral prophylaxis for protection against influenza and potentially other respiratory viral infections.

## Materials and Methods

### Nanoparticle Formulation and Synthesis

Formulations were generated by systematically varying the percentage of PEI to PEI-PEG (0%, 50%, 75%, 100%); nitrogen in polymer to phosphate in nucleic acid (N/P) ratio (3,5,7); structure of PEI (branched and linear) and molecular weight (MW) (2k/2.5k and 25k). The PEI-PEG used is 25 kDa PEI grafted with 5 kDa PEG ratio of 30 (Creative PEGWorks). To form the nanoparticles, the poly(IC) and PEI/PEI-PEG are combined by dropwise addition of 500 µL of 200 μg/mL low molecular weight poly(IC) (Invivogen, cat: tlrl-picw) to a swirling mixture of PEI/PEI-PEG. The solution is allowed to incubate at room temperature for 30 minutes, then syringe filtered with a 0.44 μm MCE (CellTreat) filter into a 100 kDa MWCO Amicon Ultra filter unit (Millipore Sigma) and spun at 14,000xg for 10 minutes at 4°C. The flow through is removed and two more washes are done with UltraPure Water (Invitrogen). Finally, the nanoparticles are eluted by a 1000xg spin for 10 minutes at 4°C and the volume is quantified by pipetting. Based on our subsequent characterization, the optimal formulation used throughout our studies consisted of 75% PEI-PEG blended with 25% 2.5kDa linear PEI at an N/P ratio of 3. These were synthesized by combining 3.4 μL of 5 mg/mL PEI (Kyfora Bio) solution with 6.7 μL 15 mg/mL PEI-PEG and 39.9 μL UltraPure water (Invitrogen), later referred to as PEI-poly(IC). A summary of the characteristics for all formulations tested is provided in **Table 1**.

**Table 1:** Summary of nanoparticle formulation ‘s composition and properties. Size and particle concentration are from NTA (ParticleMetrix) * min brightness is 80 † min brightness is 65 ‡ min brightness is 25. Highlighted formulation are the ones described in detail in this study.

| PEI-PEG Percent | Pristine PEI Percent | N/P Ratio | Pristine PEI MW | Pristine PEI Architecture | Size (nm) | Standard Deviation (nm) | Particle Concentration (particles/mL) | Heparin Kinetics | IFN Response |
|---|---|---|---|---|---|---|---|---|---|
| 0* | 100 | 3 | 25kDa | Branched | 164.75 | 63.15 | 2.55e10 | No Release | --- |
| 0* | 100 | 7 | 25kDa | Branched | 124.5 | 62.53 | 1.42e10 | No Release | --- |
| 50* | 50 | 5 | 25kDa | Branched | 141.43 | 57.43 | 3.00e10 | No Release | --- |
| 100* | 0 | 3 | --- | --- | 211.93 | 119.57 | 2.91e10 | Burst Release | --- |
| 100*<sup>†</sup> | 0 | 7 | --- | --- | 313.9* | 148.29* | 2.91e10* | Linear Release | IFN-L Dominant |
|  |  |  |  |  | 110.8<sup>†</sup> | 58.05<sup>†</sup> | 1.14e11<sup>†</sup> |  |  |
| 75<sup>†</sup> | 25 | 3 | 2 | Branched | 167.93 | 76.3 | 3.27e10 | No Release | --- |
| 75<sup>‡</sup> | 25 | 3 | 2.5 | Linear | 86.28 | 53.58 | 8.08e10 | Linear Release | IFN-B Dominant |
| 75<sup>†</sup> | 25 | 3 | 25 | Branched | 151.4 | 77.93 | 2.47e10 | No Release | --- |
| 75<sup>†</sup> | 25 | 3 | 25 | Linear | 213.83 | 99.77 | 2.63e10 | No Release | --- |
| 75<sup>‡</sup> | 25 | 5 | 2.5 | Linear | 92.85 | 50.85 | 1.40e11 | Linear Release | No Response |
| 75<sup>‡</sup> | 25 | 5 | 25 | Linear | 93.5 | 51.65 | 1.65e11 | Linear Release | No Response |
| 75<sup>†</sup> | 25 | 7 | 2 | Branched | 118.3 | 58.65 | 2.87e10 | --- | --- |
| 75<sup>†</sup> | 25 | 7 | 2.5 | Linear | 116.43 | 80.63 | 3.23e09 | --- | --- |
| 75<sup>†</sup> | 25 | 7 | 25 | Branched | 130.73 | 57 | 2.57e11 | --- | --- |
| 75<sup>†</sup> | 25 | 7 | 25 | Linear | 117.95 | 53.83 | 4.25e11 | Limited | No Response |
| 100<sup>†</sup> | 0 | 5 | --- | --- | 179.5 | 110.63 | 4.97e11 | No Release | No Response |
| 100<sup>†</sup> | 0 | 10 | --- | --- | 179.13 | 119.3 | 1.06e10 | --- | --- |

### Hydrodynamic Size and Zeta Potential Determination

The ZetaView (ParticleMetrix) instrument was used to determine the hydrodynamic size of the particles through nanoparticle tracking analysis. The nanoparticles were diluted in UltraPure water and the instrument settings were as follows: laser wavelength = 488 nm; filter wavelength = scatter; sensitivity= 95; shutter = 500; and frame rate = 30 fps. The analysis parameters were as followed: max area = 10000, min area = 10. The Zetasizer Advance (Malvern Panalytical) instrument was used to determine the surface charge through electrophoretic light scattering. The nanoparticles were diluted in 10mM NaCl.

### Heparin Displacement/ Kinetics Assessment

Heparin is a negatively charged glycosaminoglycan (GAG) with the ability to displace poly(IC) to complex with the cationic polymers. As such, polyplex stability and release kinetics in the presence of heparin is an established means to assess nucleic acid compaction within polyplex formulations. To do this, 1 µg of the complexed poly(IC) from each formulation was co-incubated separately with heparin (Sigma-Aldrich) at increasing concentrations in units of United States Pharmacopeia (USP) (0.005 USP, 0.01 USP, 0.05 USP, 0.1 USP, 0.5 USP, and 1 USP) for 15 minutes at 37°C in 10 mM HEPES (Gibco) buffer. In parallel, a standard curve was created using free poly(IC) with concentrations of 1.5 µg, 0.75 µg, 0.375µg, 0.1875µg, 0.0937µg, 0.0468µg, 0.0234µg, and zero µg in triplicate. A heparin only control (100 USP/mL) was also evaluated in triplicate to account for heparin fluorescence. Next, SYBR Gold dye (Invitrogen) was added to a final 1x concentration. SYBR Gold fluoresces at 495 nm/537 nm when intercalated with double stranded nucleic acid. The solution was incubated in the dark for 10 minutes at room temperature, then read on a Spark Multimode Microplate Reader (Tecan).

### Encapsulation Efficiency

Encapsulation efficiency was indirectly measured by separately collecting the pre-syringe filter preparation and flowthroughs during particle synthesis. The free poly(IC) concentration was measured in each sample the same way as above: the standard curve and samples were reacted with 1x SYBR Gold and fluorescence was measured on a plate reader. The amount of free poly(IC) detected in each sample was divided by the total amount of poly(IC) and multiplied by 100 to quantify the loss of cargo at each stage. The total loss subtracted from 100% gives the encapsulation efficiency.

### Cell Culture

#### Submerged culture of immortalized cells

A549s, a human immortalized alveolar type 2 cell line derived from adenocarcinoma, was used for initial screening. The cells were grown in F12k media (Gibco) supplemented with 10% fetal bovine serum (FBS) (Gibco, cat: A5209402) and 1% penicillin streptomycin (PenStrep) (Gibco) until 75-80% confluency. The cells were detached using 0.25% trypsin (Sigma Aldrich) and seeded onto 24 well plates (4 x 10^4^ cells per well) in 5% FBS F12k. The reduction in FBS concentration was meant to slow cell replication while maintaining viability.

#### Air liquid interface (ALI) culture of A549 and primary NHBE airway epithelial cells

Twelve well TransWells (Costar) were coated with 250μL of 70μg/mL type 1 collagen from rat tail (Corning). A549 cells are expanded as normal, then seeded onto the wells. When cells are confluent, the apical media is removed. The basolateral media is changed every other day for three weeks. At two weeks, the media is switched from 10% FBS 1% PS F12k to 5% FBS 1% PS F12k. To generate fully differentiated primary human airway epithelial ALI cultures, we used NHBE cells isolated above the bifurcation of the airways of a 73 year old female Caucasian were bought from Lonza (cat# CC-2540s batch # 22TL290876). NHBE cells were cultured in PneumaCult Ex Plus Basal Medium (StemCell) supplemented with PneumaCult Ex Plus 50x Supplement (StemCell), hydrocortisone (StemCell), amphotericin B (Gibco), gentamicin (Sigma-Aldrich), and PenStrep until 70-80% confluent. The cells are detached using TrypLE (Gibco) and seeded onto collagen coated (50 μg) 12 well TransWell inserts. Once confluent, the apical media is removed. The cells are then cultured in PneumaCult ALI Basal medium (StemCell) supplemented with PneumaCult ALI 10x supplement (StemCell), PneumaCult ALI 100x supplement (StemCell), PenStrep, amphotericin B, gentamycin, heparin (StemCell), and hydrocortisone. The cells are cultured for 28 days, with basal media changes every other day, at which point they are ciliated and mucus secreting. At least once a week after this point, the mucus is washed off by adding 250 μL PBS apically and allowing it to incubate at 37°C for 20 minutes and then removed.

### *In Vitro* A549 PEI-Poly(IC) Challenge

To determine if the PEI-poly(IC) could elicit an IFN response following 24 hours after treatment, submerged A549 cells were treated with 500 μL solution containing a range of polyIC doses (0.05 μg/well, 0.125 μg/well, 0.25 μg/well, 0.5 μg/well or 2.5 μg/well) diluted in 5% FBS 1% PS F12K media. After 5 hours, the media was replaced; 24 hours after the start of the treatment, the supernatant was collected, spun down at 300xg for 10 minutes at 4°C to remove cell debris, and then frozen at -80°C.

### Cytokine Quantification

The supernatant was tested for the presence of a type 1 IFN, IFN-β, via an enzyme linked immunosorbent assay (ELISA) kit (DuoSet Human IFN-β, R&D Systems) and a type 3 IFN, IFN-λ, using the ELISA kit (DuoSet Human IFN-λ 1/3, R&D Systems). The kits were used according to the manufacturer’s protocols. Absorbance was measured at 450 nm with 540 nm reference using a Spark Multimode Plate Reader (Tecan). Interpolation was done in GraphPad Prism using the sigmoidal 4PL method. For later *in vivo* experiments, mouse IFN-β DuoSet, IFN- λ 2/3 DuoSet, IFN-G DuoSet, IL-10 DuoSet, TNF-A DuoSet, and IL-5 DuoSet (all from R&D Systems) were used on tissue isolates, described below. The kits were again used according to manufacturer’s protocol. Sample absorbance was recorded using a Synergy Neo2 (Biotek).

### Virus Propagation

For our flu challenges, we used A/Udorn/307/1972, an H3N2 virus which was generously donated by Dr. Margaret Scull from the University of Maryland, College Park. The H3N2 IAV strain was selected as it is a relevant pathogen of concern given it is the leading cause of seasonal IAV sicknesses and deaths^34,35^. To expand the viruses, MDCK cells were grown in T75 flask, then infected at a multiplicity of infection (MOI) of 0.01. The MOI refers to the amount of virus per cell. The viruses were diluted in serum free DMEM and supplemented with 1.5 μg/mL TPCK treated trypsin from bovine pancreas (Worthington Biochemical). When only about 5-10% of cells were left, the supernatant was collected, spun down and the clarified supernatant was collected, aliquoted and stored at -80°C.

Plaque assays were done to determine the infectious stock concentration. Briefly, MDCKs were grown on twelve well plates in 10%FBS 1%PS DMEM, then infected with 10-fold serially diluted virus stocks (virus stocks were diluted in serum free DMEM). The plates were incubated at 37°C for one hour but were taken out to shake periodically. At the end of the hour, the virus was removed and replaced with overlay solution comprised of 1x DMEM/F12k (Gibco), 15 mM HEPES (Gibco), 2.4% sodium bicarbonate (Sigma Life Sciences), and 0.8% Oxoid agar (Thermo Scientific). The virus was incubated for 72 hours at 37°C, then fixed with 1% formaldehyde (fisher chemical) and stained with 0.1% crystal violet (Sigma Aldrich) diluted in 20% ethanol (PharmCo) to visualize plaques. The infectious concentration is in units of plaque forming units (PFU) per milliliter defined as, PFU / mL = [number of plaques / volume plated (in mL)] x dilution factor.

### *In Vitro* Protection of PEI-Poly(IC) from IAV Challenge in A549

To measure the prophylactic efficacy of our formulations, antiviral protection was directly measured by treatment with PEI-poly(IC) followed by an IAV challenge 24 hours later. The viral load was then measured 24 hours after the challenge using RT-qPCR, described below.

#### Submerged A549

Submerged A549 cells were prepared as previously described. 24 well plates were treated with 500 μL of media containing PEI-poly(IC) (0.05 μg/well) or free poly(IC) (5 μg/well) for 5 hours, then replaced with fresh 5% FBS 1% PS F12k media The doses were based on the results of the IFN stimulation experiment and were again diluted in 5% FBS 1%PS F12k media. Twenty four hours later the cells were spiked with 0.1 or 0.01 MOI of Udorn IAV. After one hour, viral inoculum was removed and replaced with serum free F12k supplemented with 0.2 μg/mL TPCK treated trypsin. This media composition was optimized to prevent A549 dissociation while allowing for IAV replication (data not shown). Infection was allowed to proceed for 24 hours. The supernatant was then collected, and the IAV concentration was quantified through reverse transcription quantitative polymerase chain reaction (RT-qPCR), described below.

#### ALI A549

The ALI A549 cells were treated apically with 50 μL of PEI-poly(IC) (0.5μg/well, 1μg/well or 5 μg/well), free poly(IC) (5 μg/well) or PBS for one hour, then removed. The PEI-poly(IC) and free poly(IC) were diluted in PBS. 24 hours later, they were spiked apically with 0.1 MOI of Udorn for one hour, then removed. The basolateral media was replaced with serum free F12k supplemented with 0.2μg/mL TPCK treated trypsin. 24 hours later, the apical wash was collected by adding 500μL PBS apically to cells and incubating for 30 minutes at 37°C. The apical wash was analyzed for IAV load via RT-qPCR. The basolateral media was also collected and analyzed for cytokine concentration via ELISA.

#### ALI NHBE

The cells were washed apically 24 hours before treatment. They were then treated with 50μL of PEI-poly(IC) (5μg/well), free poly(IC) (5μg/well) or PBS for two hours then removed. The PEI-poly(IC) and free poly(IC) was diluted in PBS. 24 hours later, the cells were challenged with Udorn at an MOI of 0.1, again incubated at 37C for two hours, then removed. 24 hours later, the apical washing and basolateral media were collected and spun down, as previously described. The apical washing was used to quantify the IAV concentration via RT-qPCR. The basolateral media was used for a lactate dehydrogenase (LDH) assay (Promega), described below.

### IAV Concentration Quantification

For our studies, viral load was quantified using RT-qPCR. Viral RNA was extracted from 200 μL of sample using the PureLink Viral RNA/DNA Mini Kit (Invitrogen) and eluted to 50 μL following the manufacturer’s protocol. Ten μL of eluant were then used with the Taqman Fast Virus 1-Step Master Mix for qPCR (Applied Biosystems) and CDC developed primers and probe for IAV (Integrated DNA Technology). The concentrations of the primers and probe are in accordance with the CDC’s protocol: 400nM for both forward primers, 600nM for reverse primer 1, 200nM for reverse primer 2, and 200nM for the probe^36^. The QuantStudio 7 Flex qPCR System (Applied Biosystems) was used with the following program: 50°C for 5 minutes → 95°C for 20 seconds → 45 cycles of 95°C for 15 seconds and 55°C for 30 seconds. The RNA content was determined using the virtual quantification tool developed by Piralla et al^37^. Percent change in IAV infection was calculated based on RNA concentration (C_RNA,sample_) measured in each sample as compared to the concentration in media-treated controls (C_RNA,media_): Percent change in IAV infection = [(C_RNA,sample_ – C_RNA,media_) / (C_RNA,media_)] x 100%.

### Cytological Cytotoxicity Assessment

The cytological safety of our formulation at efficacious doses was determined by quantifying LDH. The presence of LDH externally is associated with cytotoxicity. LDH was quantified in the basolateral compartment after treatment and subsequent viral infection using the CytoTox96 Non Radioactive Cytotoxicity Assay (Promega) following manufacturer’s instructions.

### *In Vivo* Efficacy and Safety Evaluation of Intranasally Delivered PEI-Poly(IC)

Mice were intranasally treated with PEI-poly(IC) to evaluate the immunostimulatory properties and safety profile of this formulation *in vivo*. Seven to 8-week old female Balb/c mice were purchased from Charles River Laboratories and maintained in disease free conditions at the animal facility. All procedures were performed under the animal study protocol approved by the Institutional Animal Care and Use Committee at the University of Maryland, College Park (protocol: R-JUN-25-23). The animals were treated intranasally with 10 μg / 20μL/nostril (20μg total per mouse) of poly(IC) or PEI-poly(IC) under anesthesia. This dose was selected based on prior studies of free poly(IC) which proved effective in mouse models of respiratory viral infection^26,27^. Control mice were treated with PBS. 24 hours later the mice were sacrificed, then nasal and lung tissue were collected. The tissue samples were immediately stored at -80°C.

#### Tissue homogenization

The nasal and lung tissue from 10 mice were used for cytokine quantification (n=2 PBS, n=3 free poly(IC), and n=5 PEI-poly(IC)). To prepare for cytokine quantification via ELISA, the samples were gently thawed on ice. The nasal samples were put in individual tubes with 0.5M EDTA (Invitrogen) to decalcify the bone; the EDTA was changed every day. The tissues were then individually placed on petri dishes, dissected, weighed and placed in individual 50mL conical tubes. A protease inhibitor cocktail tablet (Pierce) was added to tissue protein extraction reagent (T-PER) at a ratio of one tablet to 10mL. The resulting solution was then added to the tubes at a ratio of 1g of tissue to 20mL of tissue extraction/ protease solution. The tissue was homogenized using a handheld homogenizer, then transferred to a microcentrifuge tube and centrifuged at 10,000xg for five minutes. The supernatant was then collected and used for ELISA. Nasal and lung tissue homogenates were assessed for inflammatory cytokines including antiviral associated cytokines (IFN-β and IFN-λ), type 1 inflammatory cytokines (IFN-γ and TNF-A) and type 2 inflammatory cytokines (IL-10 and IL-5).

#### H&E Staining

The nasal and lung tissue from 6 mice were used for H&E staining (n=2 PBS, n=1 free poly(IC) and n=3 PEI-Poly(IC)). The lungs were inflated with 10% formalin (Mercedes Scientific) inserted through the trachea. The lungs were then removed and places in 50 mL conical tubes containing 10% formalin and left overnight at room temperature. The nasal tissue was also collected and placed in 10% formalin overnight. The next day, the formalin was removed and replaced with 70% ethanol and sent for pickup by an outside vendor (Histoserv). After processing and H & E staining tissue sections, we then imaged slides using Invitrogen EVOS M3000 at 20x magnification. The dorsal and ventral section of each nostril was imaged. Three images with at least one bronchiole each were taken per lung slide.

### Statistical Analysis

Statistical analysis was conducted using GraphPad Prism (10.4.2). Unpaired t-test was used to compare between two groups. One way ANOVA was used to compare multiple groups, followed by Dunnett post hoc correction. Statistical tests are also noted in the figure captions.

## Results and Discussion

### HINAR polyplexes stably form and release cargo in a heparin-dependent manner

For effective nucleic acid delivery to the lung, previous research has shown nanoparticles can be formulated with an optimized blend of PEI and PEI-PEG to be in the size range of ∼100-150nm. This is ideal so that they are able to diffuse unimpeded through mucus with minimal steric obstruction^30^. To determine the optimal conditions for production of poly(IC) loaded polyplexes, nanoparticle tracking analysis (NTA) was used to determine the hydrodynamic size of the particles. We systematically varied N/P ratio, percentage of PEI and PEI-PEG, polymer MW as well as structure (linear or branched) (**Fig 1A**). The results of our formulation screening are summarized in **Table 1**. Based upon measured physicochemical characteristics of formulations tested, the optimal HINAR formulation used throughout our studies consisted of 75% w/w PEI-PEG and 25% w/w 2.5 kDa linear PEI at an N/P ratio of 3 yielding ∼93% encapsulation efficiency. As compared to poly(IC) in solution, HINAR polyplexes show an apparent decrease in size (∼130 nm vs ∼86 nm) consistent with the compaction of poly(IC) (**Fig 1B**). In therapeutic applications, NP delivery systems should be stable enough to reach the epithelium, but still capable of releasing the RNA cargo in the cytoplasm. To characterize the release kinetics, a heparin release assay was done. Heparin is a heavily sulfated glycosaminoglycan with a strong net negative charge and in the presence of our polyplexes, heparin competes with poly(IC) for binding with PEI/PEI-PEG. HINAR show a gradual increase in released poly(IC) with increasing heparin concentrations, indicating the ability to release their cargo **(Fig 1C)**. The hydrodynamic size and heparin displacement for an alternative HINAR formulation consisting of PEI-PEG at an N/P ratio of 7 were also assessed (**Fig S1A,B**). We note significant increases in surface charge for both PEI-poly(IC) polyplexes compared to poly(IC) which had a strongly net-negative charge (**Fig S1C**).

**Figure 1.**
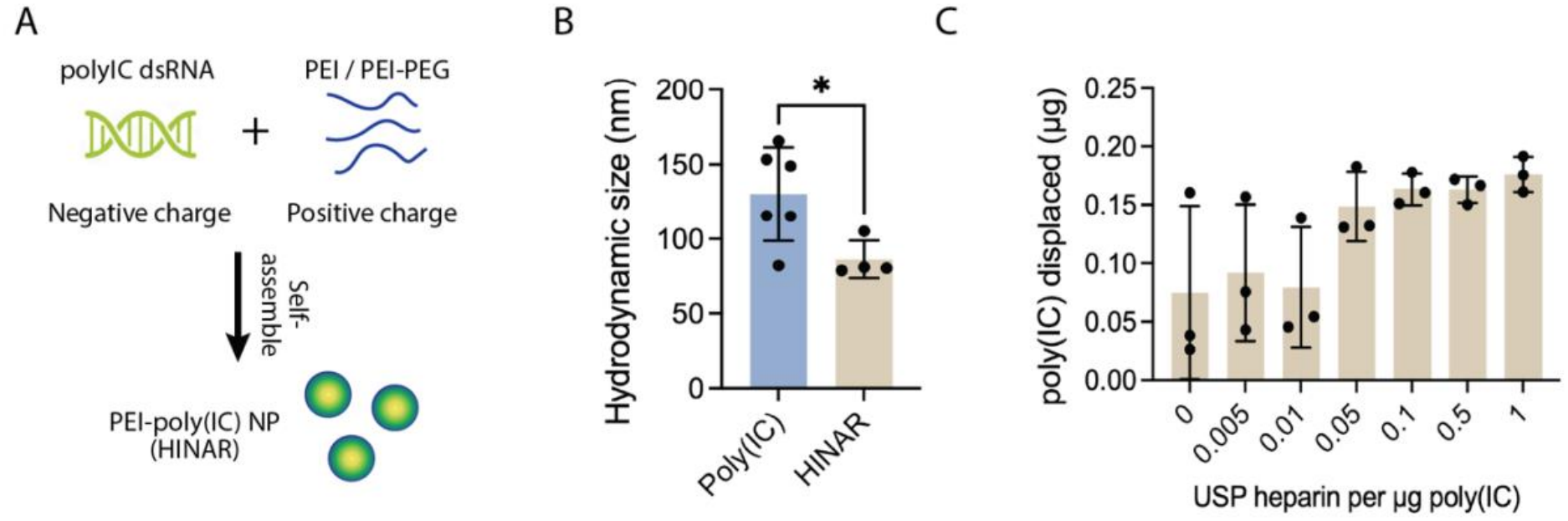
Physiochemical characterization of HINAR formulation. (A) Schematic illustrating HINAR formulation strategy. (B) Hydrodynamic size n=6 poly(IC) and n=4 HINAR formulation. (C) Heparin displacement assay n=3, ****p≤0.0001, ***p≤ 0.001, **p≤ 0.01, *p≤ 0.05, and ns p> 0.05 two-tailed t test with 95% confidence level.

### HINAR polyplexes stimulate IFN production and inhibit IAV infection at varied infectious dose *in vitro*

To test efficacy of the HINAR formulation, A549 cells were incubated with poly(IC) or HINAR for 5 hours and assayed to assess IFN production as well as protection against IAV infection. To assess IFN production, the supernatant was collected 24 hours after treatment and tested for IFN-β or IFN-λ concentration using ELISA (**Fig 2A**). HINAR treated cells showed peak IFN stimulation at a 0.05 μg dose and it strongly favored production of IFN-β with minimal IFN-λ detectable (**Fig 2B**). It should be noted free poly(IC) treatment did not elicit detectable levels of IFN at all concentrations tested (**Fig S2A,B**). The response of A549 cells to HINAR polyplexes was not linearly dose dependent (**Fig S2C,D**), consistent with what has been reported in the literature^27^.

**Figure 2.**
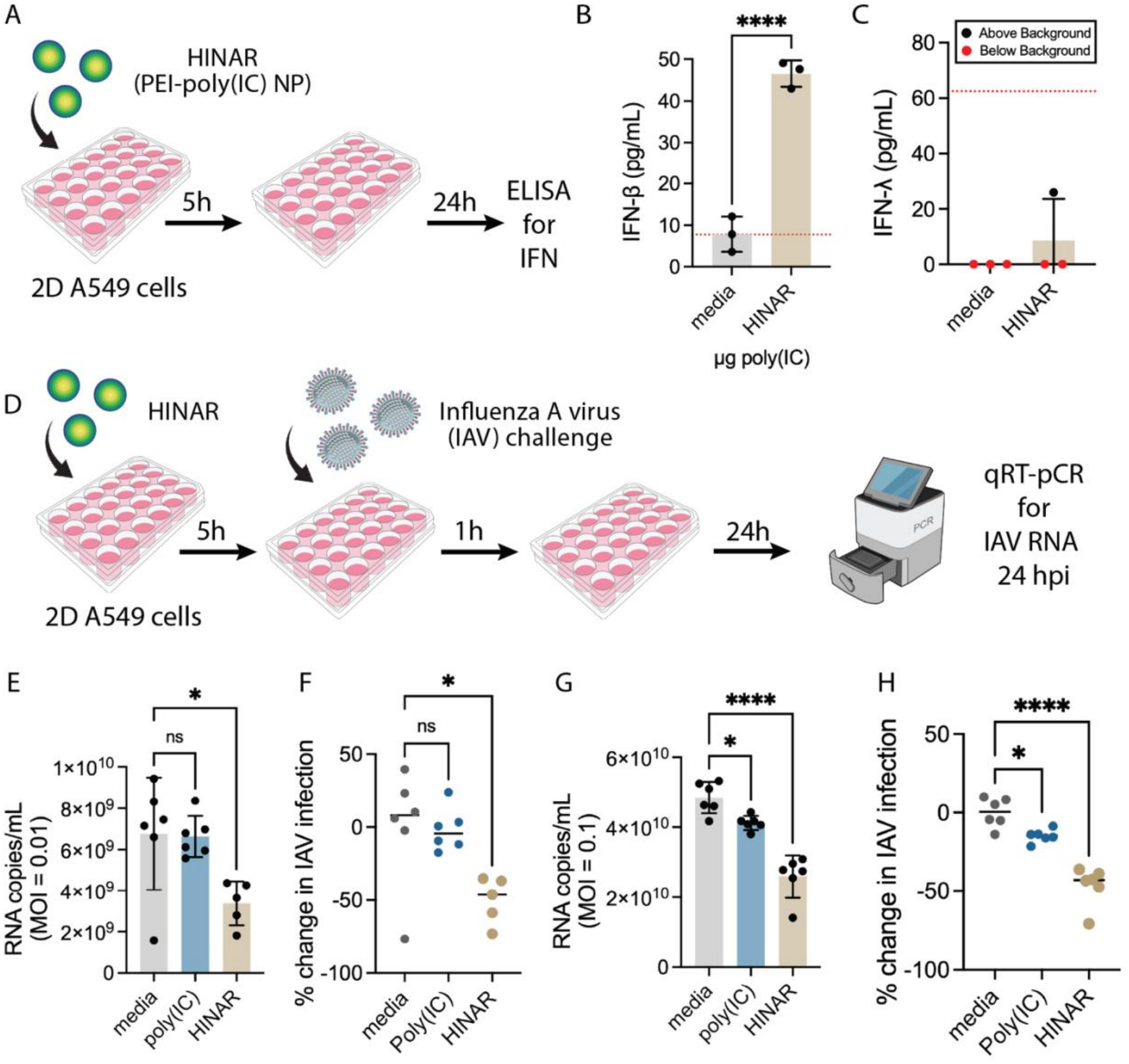
HINAR polyplexes stimulate IFN production and inhibit IAV infection at varied infectious dose *in vitro*. (A) Schematic overview of experimental procedure for IFN quantification of submerged A549 cells in response to HINAR treatment. ELISA quantification for (B) IFN-β and (C) IFN-λ production following HINAR treatment. Dotted red line indicates the lower limit of detection for the ELISA kit. n=3 wells per group and each point shows the average of two ELISA readings. Data below background signal intensity limit is considered zero and highlighted red. As a result of no detectable IFN-λ in 5/6 samples analyzed in media and HINAR-treated cultures, no statistical comparisons can be made in panel (C). (D) Schematic overview of experimental procedure for prophylactic HINAR treatment and IAV challenge., (E) qRT-pCR quantification of IAV RNA copies in collected media supernatants and (F) percent change in comparison to media treated controls after challenge with IAV at MOI=0.01 (n=3 wells per group). (G) Quantification of RNA copies/mL (left) and (H) percent change in infection compared media-treated controls after challenge with IAV at MOI=0.1 (n=3 wells per group). (E-H) Each point represents the average of two RT-qPCR readings per well. ****p≤0.0001, ***p≤ 0.001, **p≤ 0.01, *p≤ 0.05, and ns p> 0.05 based upon one-way ANOVA with 95% confidence level and post hoc Dunnett correction.

Next, IFN-mediated protection against IAV challenge in A549 cultures was tested. A549 cells were grown and treated with either media, 5μg of poly(IC) or 0.05 μg of the HINAR formulation. The next day, cultures were challenged with Udorn IAV at multiplicities of infection (MOI) of 0.01 and 0.1 (**Fig 2C**). We sought to compare how protective our formulation was at varied MOI as previous data from IFN clinical trials has shown IFN treatment was only effective when the initial viral load was high^9,20^. However, at both MOI tested, there was significant protection in response to HINAR pretreatment with ∼50% reduction in IAV RNA copies (**Fig 2D,2E**). The free poly(IC) group also provided protection at MOI=0.1 with a ∼15% decrease in viral load. However, at MOI=0.01 there was no protection achieved. Interestingly, a variant of our HINAR formulation composed of 100% PEI-PEG with N/P=7, gave a response that favored IFN-λ, (**Fig S2E,F**) showing that IFN response can be modulated based on the formulation of the nanoparticle. However, this variant of the formulation did not prove as effective at preventing IAV infections (**Fig S3**), ∼34% reduction at MOI=0.1 and ∼43% reduction at MOI=0.01. However, the bias in IFN-λ induction may be beneficial to improve the tolerability of this treatment and as such, this alternative formulation strategy may warrant further testing in the future.

### HINAR polyplexes reduce infection in human lung epithelial models *in vitro*

To test the HINAR formulation strategy in a more representative *in vitro* model of the human lung epithelium, we established air-liquid interface (ALI) cultures of A549 lung epithelial cells (**Fig 3A**). When grown at ALI, A549 cultures become polarized, forming tight junctions, and can secrete surfactant which may pose barriers to delivery and NP uptake. Since intranasal delivery of these formulations would result in apical (airway facing) exposure to the epithelium, HINAR polyplexes were delivered apically to A549 ALI cultures at 3 doses ranging from 0.5 µg, 1 µg, and 5 µg of poly(IC). The following day, ALI cultures were challenged with IAV at an MOI of 0.1 and are washed to remove inoculum after 1 hour. Twenty-four hours post-infection, the basolateral media was collected for assessment of IFN production via ELISA and apical washings were collected to measure IAV RNA copies via qRT-pCR. While no significant differences in IFN production were observed across conditions, we do note a trend towards greater IFN-λ and IFN-β after a 5 µg dose of HINAR polyplexes (**Fig 3B, 3C**). Nevertheless, we found a 5 µg dose of HINAR was able to significantly reduce the IAV load by ∼82% as measured by qRT-pCR in A549 cultures whereas free poly(IC) at an equivalent 5 µg dose did not decrease viral load (**Fig 3D**).

**Figure 3.**
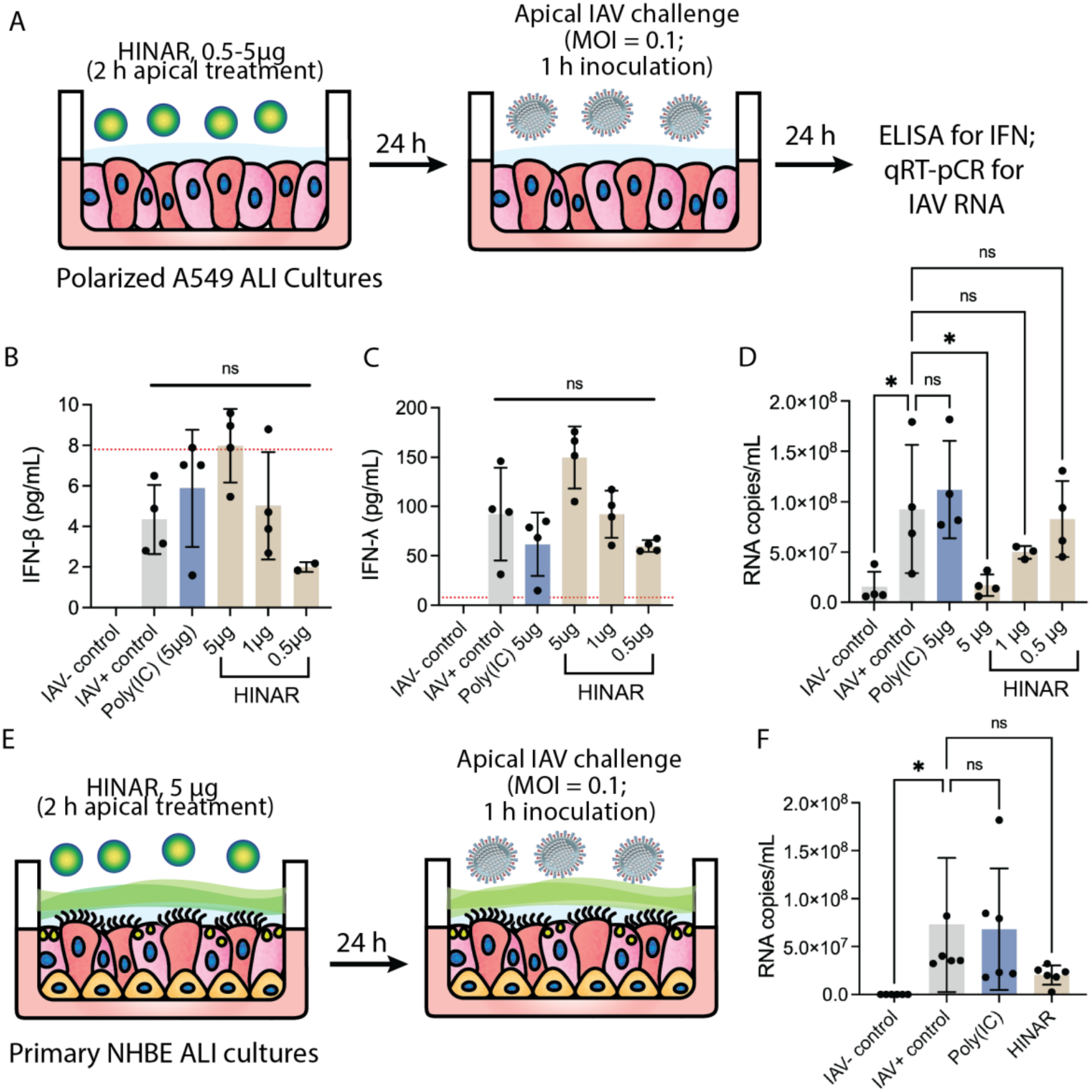
HINAR polyplexes reduce infection in human lung epithelial models *in vitro*. (A) Schematic overview of experimental procedure for IFN production and IAV infection in A549 ALI epithelial cultures prophylactically treated with HINAR formulation. (B,C) ELISA measurements for basolateral concentrations of IFN-β (B) and IFN-λ (C). Dotted red line is lower limit of detection of the kits. Each point is the average of two ELISA readings. n=4 per treatment group (D) Quantification in IAV RNA copies/mL in comparison to untreated IAV-infected (IAV+) controls after challenge at MOI=0.1 (n=4 wells per group). Data points show the average of 2 readings per well. ****p≤0.0001, ***p≤ 0.001, **p≤ 0.01, *p≤ 0.05, and ns p> 0.05 one way ANOVA with 95% confidence level and post hoc Dunnett correction. (E) Schematic overview of experimental procedure for IAV infection in fully differentiated NHBE airway epithelial cultures prophylactically treated with HINAR formulation. (F) Quantification in IAV RNA copies/mL in comparison to untreated IAV-infected (IAV+) controls after challenge at MOI=0.1 (n=3 wells per group, 2 reading per well). ****p≤0.0001, ***p≤ 0.001, **p≤ 0.01, *p≤ 0.05, and ns p> 0.05 based upon one way ANOVA with 95% confidence level and post hoc Dunnett correction.

Based on these initial results in the A549 model, we sought next to evaluate the HINAR formulation using a more complex, physiological model of the lung airways. Specifically, we initiated cultures of primary normal human bronchial (NHBE) epithelial cells grown at ALI for over 28 days, leading to differentiation into a pseudostratified, multi-ciliated epithelium with active mucus production on the apical surface (**Fig 3E**). Using a similar IAV challenge protocol as used in the A549 ALI model, NHBE ALI cultures were treated apically with their respective treatment (PBS, 5 µg poly(IC), or 5 µg HINAR) for 2 hours. The next day NHBE cultures were challenged with IAV for two hours, and finally on the third day, apical washes were collected for assessment of viral RNA concentration. Although no significant differences were observed between group, there was a ∼72% decrease in viral copy numbers in the HINAR treated group compared to the PBS treatment group (**Fig 3F**). The lack of statistical significance can likely be attributed to the variability in infection in the more complex NHBE ALI model. The infectious dose used for these studies may have been below the viral load needed to establish extensive infection in this model. However, we would also need to confirm higher MOI do not have cytopathic effects which would confound comparisons between treatment groups. In addition, we could include multiple doses of HINAR in the future to see if this enables a more robust protective effect as compared to the single doses used in the current work.

### Local antiviral and immunomodulatory cytokine responses *in vivo* following intranasal delivery of HINAR

To determine if HINAR can induce an antiviral state in the nasal tract, an *in vivo* study was conducted in mice to evaluate local antiviral, pro-inflammatory, and anti-inflammatory cytokine levels following intranasal dosing (**Fig 4A**). Mice were given an intranasal dose of 20 μg of poly(IC) and HINAR polyplexes with intranasal dosing with PBS as a control. The next day, mice were sacrificed, and the nasal and lung tissue were harvested for cytokine quantification for IFN-β and IFN-λ as markers of antiviral responses and IFN-γ, TNF-α, IL-10, and IL-5 to evaluate the broader type 1 and type 2 immune response following HINAR treatment (**Fig 4B-G)**. As compared to poly(IC) treated mice, HINAR treated mice exhibited significantly greater production of IFN-β in nasal washings. In addition, IL-10 was significantly increased as compared to PBS and poly(IC) treated mice. This may be indicative of a type 2 immune response which could indicate resolution of pro-inflammatory immune responses following HINAR treatment. Interestingly, HINAR-treated mice were the only group that consistently exhibited detectable IFN-γ levels above background. While also indicative of underlying immune activation, this response could potentially be advantageous in the mounting of cell-mediated (e.g. T cell) antiviral immune responses upon subsequent exposure to IAV or other viral pathogens. However overall, we did not observe significant responses following HINAR treatment for most inflammatory markers tested, suggesting an overall mild antiviral and immune response under these treatment conditions. In addition, there was minimal expression of these inflammatory markers in harvested lung tissues (**Fig S4**) from HINAR-treated mice which is likely a result of the intranasal route of administration.

**Figure 4.**
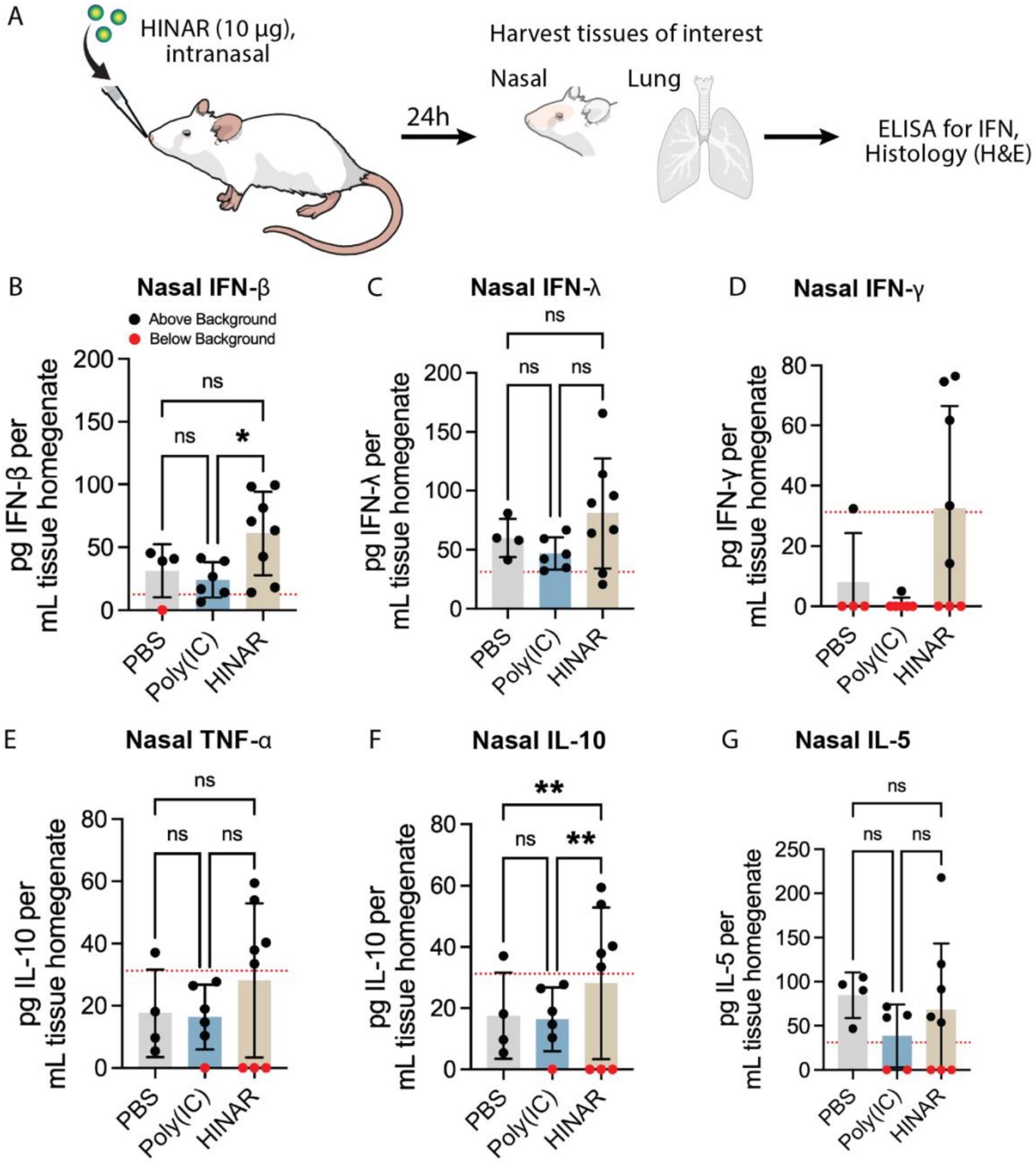
Local antiviral and immunomodulatory cytokine responses *in vivo* following intranasal delivery of HINAR. (A) Schematic overview of experimental procedure for quantification of antiviral and inflammatory responses *in vivo* following intranasal delivery of HINAR polyplexes. ELISA-based quantification of nasal IFN-β (B) IFN-λ (C) IFN-γ (D) TNF-α (E) IL-10(F) and IL-5(G). Each point shows the average of two ELISA replicates as material allowed. Two separate parts of the nasal tissue were isolated and treated as separate biological replicates per mouse, as material allowed. The dotted red line shows the limit of detection of the kit. Data below background signal intensity limit is considered zero and highlighted red. With IFN-γ only detectable in n=1 sample for PBS and polyIC treatment groups, no statistical comparisons can be made in panel (D). ****p≤0.0001, ***p≤ 0.001, **p≤ 0.01, *p≤ 0.05, and ns p> 0.05 based upon one way ANOVA with 95% confidence level and post hoc Dunnett correction

Importantly, we did not observe any gross histological changes to the nasal tissues suggesting our treatment has minimal undesirable side effects (**Fig S5**). However, based on these initial findings, further optimization of our HINAR treatment strategy will be necessary before proceeding to *in vivo* evaluation of antiviral protection. While local (nasal) delivery of polyIC at the dose selected for these studies has been shown to be protective in mouse models of viral infection ^26,27^ the type of poly(IC) used in these studies, and its potential influence on the findings, is not readily apparent. Specifically, it has been shown poly(IC) from the same vendor (Invivogen) with higher molecular weight is more inflammatory than poly(IC) with lower molecular weight. For safety considerations, we chose to formulate with low molecular weight poly(IC) which may have reduced the potency of our formulation *in vivo*. However, prior work has shown Invivogen’s low MW poly(IC) can illicit an effective immune response and cytokine upregulation with 25 ug dose when delivered intramuscularly^38^. However, as our dose (20 µg) was split between the nostrils, the effective dose in the nasal cavity might have been lower than what was used in this prior study. As such, we will further assess the effectiveness the HINAR formulation with dose escalation and/or repeated dosing regimens over shorter and longer time points to determine the best prophylactic strategy to establish an antiviral state in the nasal tract.

## Conclusion

In summary, a promising new nanoformulation of poly(IC) (HINAR) was developed capable of eliciting IFN-β and IFN-λ production and demonstrated protective efficacy against IAV infection in human lung epithelial cell culture models. In mice, HINAR treatment also increased IFN-β and IFN-γ levels in the nasal tract of mice. Importantly, the formulation did not induce detectable cytotoxicity *in vitro* or overt tissue damage *in vivo*, supporting its potential as a safe and effective approach for stimulating antiviral immunity in the airways. Several limitations, however, warrant consideration. Additional dose optimization studies will need to be conducted *in vivo* to identify a strategy to robustly induce an antiviral response and with this, additional testing of *in vivo* protection against IAV can subsequently be evaluated. For our *in vitro* work, cytokine production and viral burden were assessed at a single timepoint. Consequently, we cannot determine whether the measured cytokine levels reflect peak responses or whether earlier cytokine induction contributed to the observed protection. Similarly, viral burden may have continued to decline beyond the sampling period, potentially resulting in an underestimation of our formulation’s antiviral efficacy. For example, PEG-IFN-λ treatment was previously shown to significantly reduce SARS-CoV-2 viral load at day 7 post-treatment.^9^ Future studies incorporating longitudinal measurements of cytokine production and viral load will be necessary to define the kinetics of the antiviral response, identify the optimal therapeutic window, and determine the durability of protection.

## Acknowledgements

This project was funded by the National Institutes of Health (R01 HL160540, U19 AI162130).

## Author contributions

S.D. and G.A.D. conceptualized the project and designed experiments. S.D., A.S., and T.Y. conducted experiments and led data analysis. S.D. and G.A.D. wrote the article. All authors have given approval to the final version of the manuscript.

## Data Availability

Data can be made available upon request.

