## Supplementary Information for "Engineering host-directed immunostimulatory nanoparticles for protection against influenza A infection"

*Correspondence to: Gregg Duncan, email: gaduncan@umd.edu


### Supplementary Information

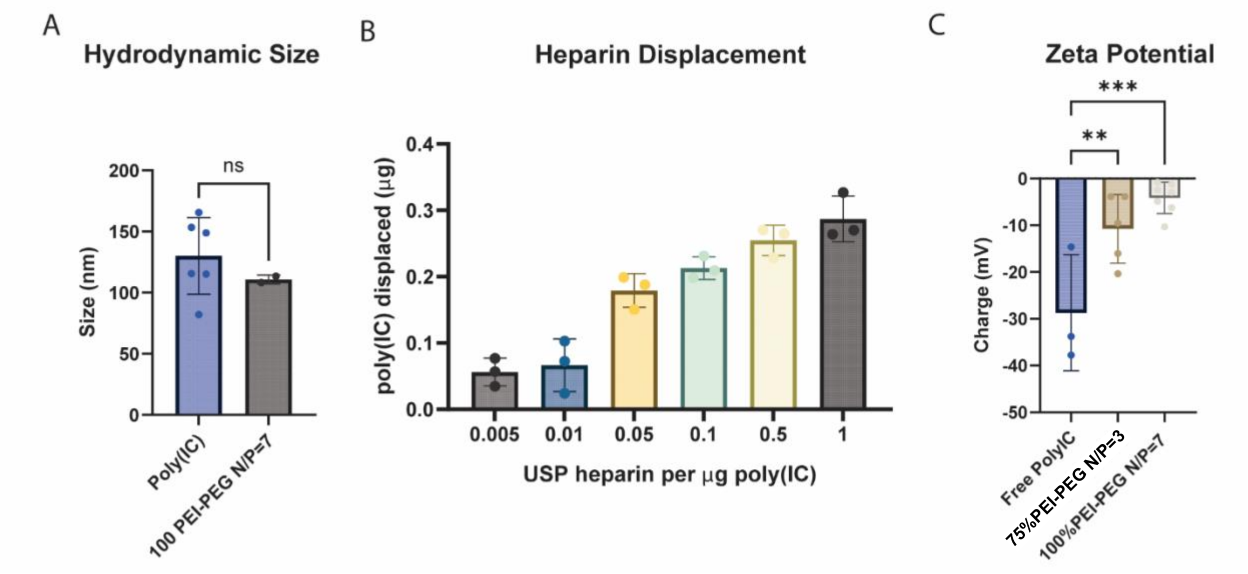



**Figure S1.** Physiochemical characteristics of HINAR formulations consisting of 100% PEI-PEG polyplexes at N/P=7. (A) Hydrodynamic size of poly(IC) and 100% PEI-PEG N/P=7. (B) Heparin displacement assay. (right) Zeta potential for free poly(IC), 75% PEI-PEG at N/P=3 (optimized formulation), and 100% PEI-PEG at N/P=7. ****$p \leq 0.0001$, ***$p \leq 0.001$, **$p \leq 0.01$, *$p \leq 0.05$, and ns $p > 0.05$ two-tailed t test with 95% confidence level.

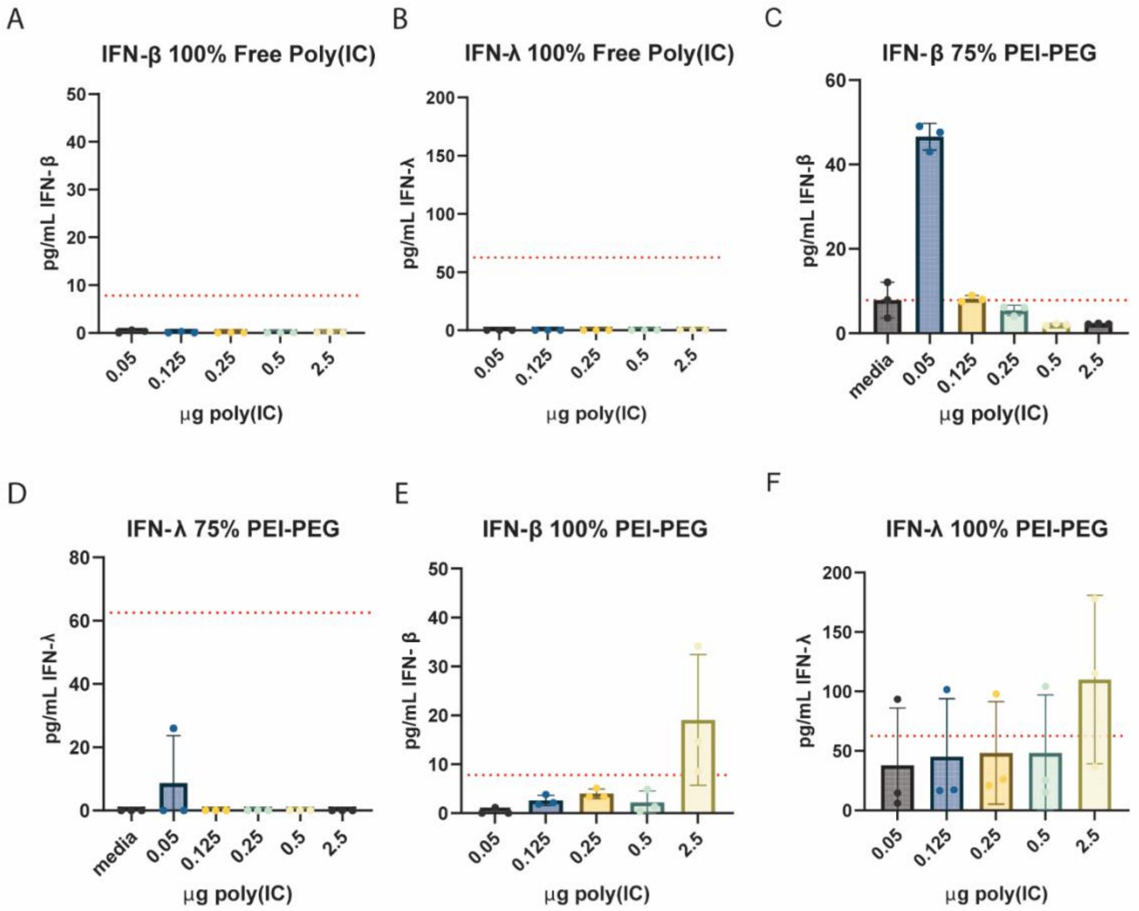


**Figure S2.** Response of submerged A549 cells to a varying dose of free poly(IC), 75% PEI-PEG polyplexes at N/P=3 (optimized HINAR formulation), and 100% PEI-PEG polyplexes N/P=7. IFN-β and IFN-λ stimulation at concentrations ranging from 0.05–2.5 μg of free poly(IC) (A,B), 75% PEI-PEG (C,D) and 100% PEI-PEG (E,F). Dotted red line shows the lower limit of detection of the kit. Each point is the mean of two ELISA replicates n=3 wells per group.

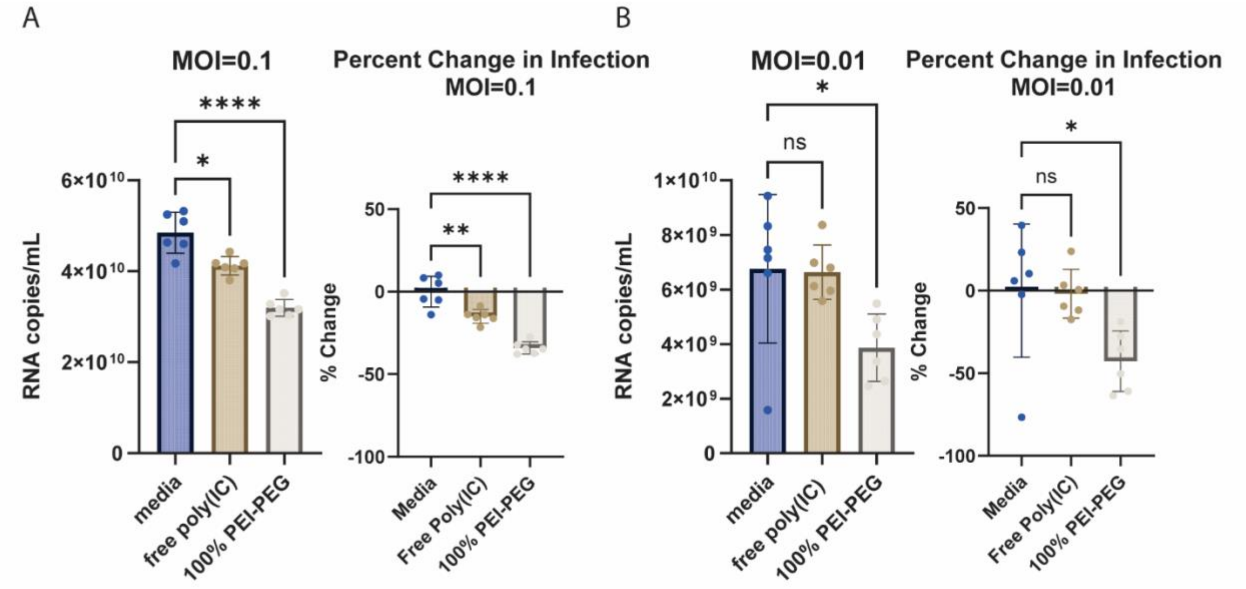


**Figure S3.** Protection against IAV in submerged A549 cells in response to 100% PEI-PEG N/P=7. (A) Quantification in RNA copies/mL (left) or percent change in comparison to the average media treatment group (right) of the supernatant in response to MOI=0.1 IAV challenge of the respective prophylactic treatment groups n=3 wells per group and n=2 RT-qPCR readings per well (B) Quantification in RNA copies/mL (left) or percent change in comparison to the average media treatment group (right) of the supernatant in response to MOI=0.01 IAV challenge of the respective prophylactic treatment groups n=3 wells per group and n=2 RT-qPCR readings per well ****$p≤0.0001$, ***$p≤ 0.001$, **$p≤ 0.01$, *$p≤ 0.05$, and ns $p> 0.05$ one way ANOVA with 95% confidence level and post hoc Dunnett correction.

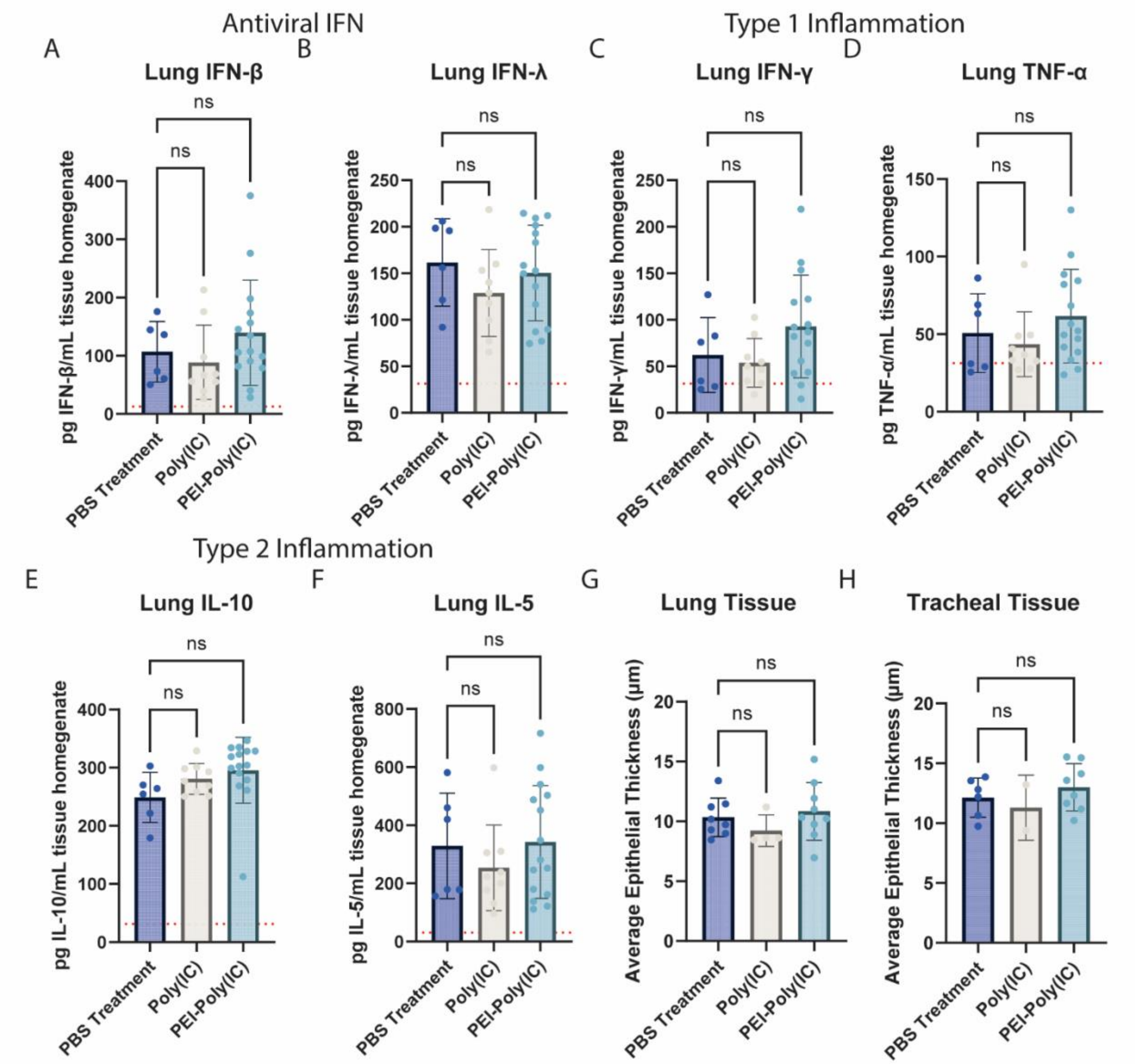


**Figure S4.** Lung and tracheal in vivo safety and efficacy study in mice in response to HINAR. (A) Quantification of nasal IFN-β (A) IFN-λ (B) IFN-γ (C) TNF-α (D) IL-10 (E) and IL-5 (F) For each mouse the lung and trachea were separated into three parts, each representing a biological replicate, as material allowed. Each point shows the average of two technical ELISA replicates, as material allowed.

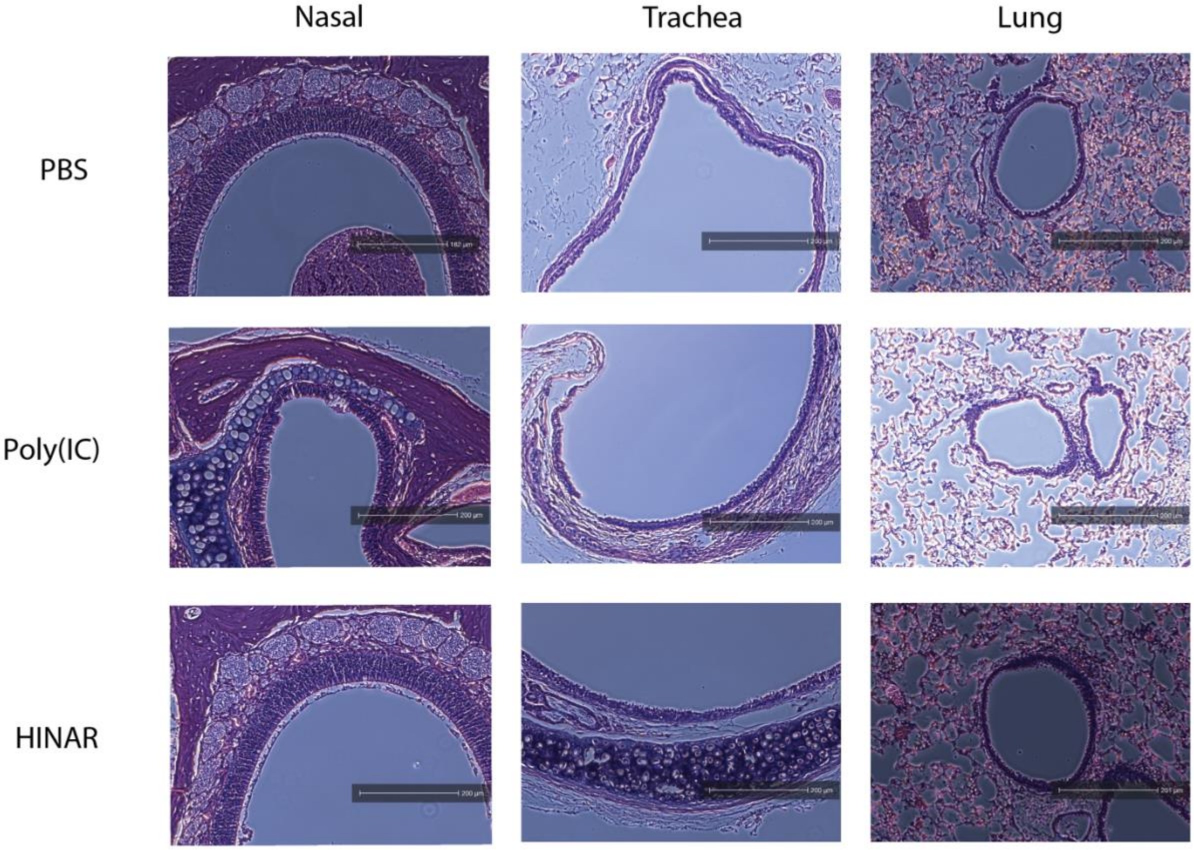


**Figure S5.** Representative histological images from nasal, tracheal, and lung tissue from mice following treatment with PBS, polyIC and HINAR. Scale bar = 200 µm.
